# Characterizing transcriptome dynamics during human iPSC-derived megakaryocyte maturation with g-PRISM: a simple and versatile framework

**DOI:** 10.64898/2026.12.18.774546

**Authors:** Takumu Maehashi, Yukino Kawai, Si Jing Chen, Yasuo Harada, Takuya Yamamoto, Naoya Takayama, Koji Eto, Momoko Hayamizu

## Abstract

**MOTIVATION:** Cellular maturation is a dynamic process in which coordinated changes across thousands of genes progressively reshape cell state and function. Yet how these transcriptome-wide programs unfold along maturation trajectories remains incompletely characterized. Most existing trajectory inference methods were developed to reconstruct branching paths of cell differentiation and are not optimized for essentially linear maturation processes. More importantly, it remains challenging not only to define the global dynamics of gene expression during maturation, but also to systematically identify and prioritize a small number of previously unrecognized candidate key genes from transcriptome-wide data. A framework that can both capture the global dynamics of gene expression and extract biologically informative candidate genes from these complex patterns is therefore needed. To address this gap, we developed g-PRISM (Gene expression dynamics modeling along the PRIncipal trajectory of Stem cell Maturation), a statistically grounded framework that models gene expression kinetics along maturation trajectories and helps interpret transcriptome-wide dynamics by classifying genes according to their kinetic patterns and prioritizing those with pronounced dynamics.

**SUMMARY:** Maturation of stem cell-derived progenitors involves transcriptome-wide expression changes, yet these dynamics remain difficult to characterize systematically. We present g-PRISM, a simple, versatile framework that defines a principal-component-based maturation axis, models gene-wise expression kinetics, and summarizes the transcriptome-wide kinetic landscape in a Global Dynamics Map. The map systematically classifies genes by kinetic pattern and highlights genes with pronounced dynamics. In our single-cell RNA sequencing data of human iPSC-derived megakaryocyte maturation over 3 days, g-PRISM recovered biologically coherent marker kinetics and revealed broader maturation-associated programs. In published bulk RNA sequencing data of human pluripotent cell-derived cardiomyocyte maturation over 60 days, g-PRISM recapitulated the original study’s findings while providing a more systematic and fine-grained view of gene kinetics and candidate key genes. g-PRISM thus systematically characterizes gene expression kinetics during cell maturation across data modalities, cell lines, and time scales.

## INTRODUCTION

Human pluripotent stem cells (hPSCs), including induced pluripotent stem cells (iPSCs), hold transformative potential for regenerative medicine and cell therapy because they can, in principle, be differentiated into any somatic cell type. A central challenge in stem cell biology and engineering is therefore to direct the differentiation of these cells toward a desired cell type and to drive their subsequent maturation to a functional state suitable for clinical use. Human iPSC-derived immortalized megakaryocyte progenitor cell lines (hiPSC-imMKCLs) represent a notable example of this paradigm, as they can proliferate indefinitely in vitro and mature into megakaryocytes (MKs) that serve as an attractive source of platelets for transfusion products^1, 2^. A clinical trial^3^ demonstrated the feasibility of iPSC-derived platelet transfusion as an alternative to the current donor-dependent blood transfusion system. Despite these advances, the transcriptional programs governing hiPSC-imMKCL maturation remain incompletely characterized, limiting our ability to better understand, control, and optimize their maturation process.

Single-cell RNA sequencing (scRNA-seq) has advanced research in stem cell biology and engineering by enabling transcriptome analysis of individual cells and revealing heterogeneity within cell populations. To reconstruct cellular differentiation trajectories from such static snapshots and order cells along these trajectories in “pseudotime,” many trajectory inference (TI) methods have been developed, from early unsupervised frameworks such as Monocle^4^ and SCUBA^5^ to more recent tools including Monocle 3^6^ and Slingshot^7^. A comprehensive benchmark of TI methods^8^ demonstrated that the choice of method should depend on trajectory topology and dataset characteristics, underscoring that no single method is universally optimal. Indeed, when the biological question concerns the maturation of cultured stem cell-derived progenitors toward a single target cell type, the underlying trajectory is expected to be essentially linear and unbranched. In this setting, the primary analytical goal is not topology discovery, but rather the accurate recognition of the linear maturation trajectory and the reconstruction of gene expression kinetics along this single axis. As most TI methods are designed to recover complex or branching differentiation trajectories, the best method for studying such maturation processes remains unclear.

Principal component analysis (PCA)^9,10^ is a standard method of dimension reduction, and the first and second principal components (PC1 and PC2, respectively) are particularly useful for visualization. Although PC1-based pseudotime is often used only as a naive baseline in TI benchmarks^11^, its simplicity is a virtue when the process is genuinely linear^8^. In fact, the utility of PC1-based cellular ordering has been demonstrated in several contexts: Zagar et al. (2011)^12^ applied it to microarray data from differentiating embryonic stem cells, Zeng et al. (2017)^13^ used it to characterize beta-cell maturation from pancreatic scRNA-seq data, and Cuomo et al. (2020)^14^ applied it to scRNA-seq data from iPSCs differentiating toward endoderm and compared the resulting cellular ordering with those determined by alternative methods (e.g., principal curve analysis^15^). However, a unifying framework for comprehensively modeling gene expression kinetics across tens of thousands of genes along the estimated pseudotime and characterizing transcriptome-wide dynamics during maturation has not yet been fully established. Such a framework should enable systematic classification of genes by the shape of their kinetics, grouping of genes with similar kinetic patterns, and identification of genes with pronounced kinetic patterns.

To address this need, we developed g-PRISM (Gene expression dynamics modeling along the PRIncipal trajectory of Stem cell Maturation), a simple and versatile framework for characterizing transcriptome dynamics during cell maturation from scRNA-seq or bulk RNA-seq data. Using PC1 as a maturation axis after assessing its biological validity, g-PRISM combines two complementary types of analysis. For individual genes, it models expression kinetics by ordinary least-squares polynomial fitting, with the degree selected by cross validation for scRNA-seq data and by the small-sample-corrected Akaike information criterion (AICc) for bulk RNA-seq data. For a transcriptome-wide view, it fits a quadratic curve to every gene to construct a two-dimensional parameter space, the Global Dynamics Map. This map classifies all analyzed genes by the shape of their kinetics (accelerated, almost-linear, or decelerated increase or decrease; transient increase or decrease; and weak trend) and highlights genes with pronounced dynamics. It also enables comparison of transcriptome-wide dynamics across datasets from different cell lines, data modalities, and time scales. Based on PCA and least-squares polynomial fitting, g-PRISM requires little parameter tuning, yields reproducible results, and scales to the analysis of tens of thousands of genes.

We apply g-PRISM to scRNA-seq data of maturing hiPSC-imMKCLs (Day 0 to Day 3) and confirm that PC1-based pseudotime reconstructs biologically coherent expression dynamics of established maturation markers such as *TUBB1, NFE2*, and *HMGA1*, whereas Monocle 3, Slingshot, and principal-curve-based methods fail to recover a biologically valid trajectory on these data. Building on this pseudotime axis, we infer the gene expression kinetics along the maturation trajectory for all analyzed genes and find that imMKCL maturation involves not only programs governing morphological change and platelet biogenesis but also immune- and senescence-related transcriptional programs.

Beyond imMKCLs, single-cell analysis and time scale, g-PRISM recovers interpretable dynamics from bulk RNA-seq time-course data of human pluripotent stem cell-derived left ventricular cardiomyocytes (hPSC-LV-CMs) collected from Day 0 to Day 60 of maturation^16^. Our reanalysis of this published dataset agrees with the insights drawn in the original study, while placing established stage-specific markers more distinctly among the most dynamic genes of the whole transcriptome. These applications demonstrate the effectiveness of g-PRISM in analyzing the transcriptional dynamics of cellular maturation across data modalities and stem cell systems.

## RESULTS

### The first principal component accurately captures maturation of lineage-committed cells

We established the foundation for g-PRISM through preliminary analyses, which confirmed the utility of PC1 as pseudotime of cell maturation. We present the key findings from two datasets.

We first obtained single-cell RNA-seq data of the maturation of hiPSC-imMKCLs. Self-renewing imMKCLs were maintained under doxycycline-on (Dox-ON) conditions to promote proliferation^1^, and their maturation was induced by doxycycline withdrawal (Dox-OFF), followed by scRNA-seq profiling from Day 0 to Day 3 of maturation (Figure 1A). As is typical of scRNA-seq datasets, including ours, chronological sampling time was a poor predictor of the maturity of individual cells, owing to their inherent heterogeneity in maturation speed (Figure 1B). Such heterogeneity among uniformly cultured cells has motivated the development of many TI methods that estimate pseudotime to reorder cells according to their maturation or differentiation stages.

**Figure 1.**
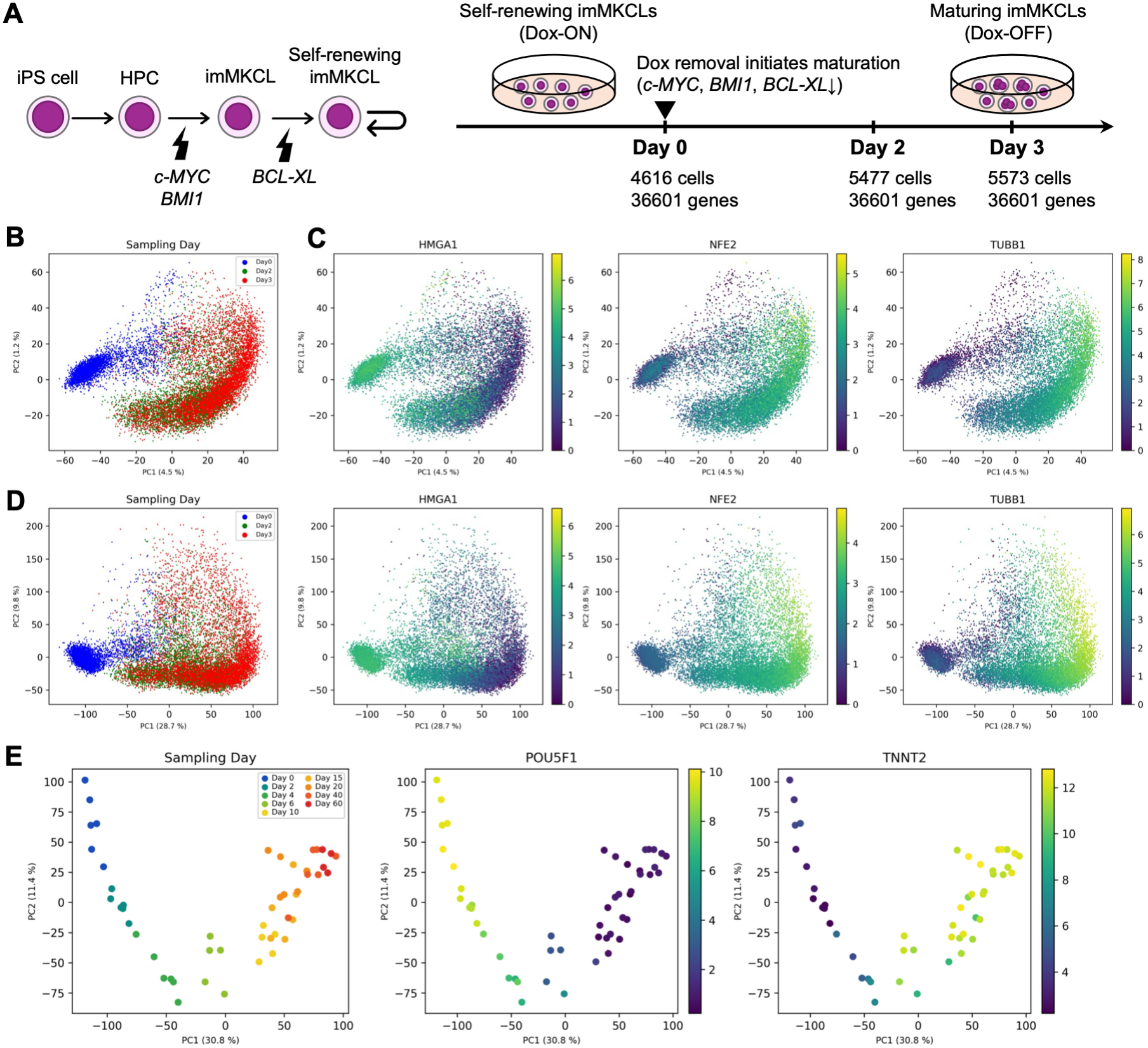
Preliminary findings from two analyzed datasets justify the PC1-based approach. (A) Experimental design for single-cell RNA-seq data acquisition from human iPSC-derived imMKCLs at Day 0, Day 2 and Day 3 after maturation induction by doxycycline withdrawal. (B) PCA result for imMKCL data, colored by sampling day. (C) PCA result for imMKCL data, colored by expression values of representative maturation markers *TUBB1* and *NFE2* and immaturity marker *HMGA1*. (D) PCA result for RECODE-preprocessed imMKCL data, colored as in (B) and (C). (E) PCA result for published bulk RNA-seq data of hPSC-LV-CM maturation over 60 days^16^, colored by expression values of immaturity and maturity markers, *POU5F1* and *TNNT2*, respectively.

Although pseudotime inference may require complex methods when the true topology is unknown, this task turned out to be straightforward for this dataset. As hiPSC-imMKCLs are lineage-committed, their maturation is expected to follow a unidirectional process without differentiating into multiple cell types. Also, unlike primary cells obtained from in vivo sources, the uniform in vitro culture conditions minimize transcriptomic variations arising from environmental heterogeneity. Therefore, it is biologically rational to employ a linear trajectory model to analyze this dataset, as supported by the PCA results (Figure 1C), where the expression of MK maturation markers *TUBB1* and *NFE2* monotonically increased while immaturity/proliferation marker *HMGA1* monotonically decreased along the PC1 axis. In this study, we preprocessed the scRNA-seq raw count data using RECODE^17^ (STAR Methods) to obtain PC1 with a greater contribution rate and to ensure it effectively represents a biologically meaningful variation (Figure 1D). We tested other popular dimension reduction methods, such as UMAP^18,19^ and t-SNE^20^ but none of them yielded a superior maturity axis to PC1 from the same processed data (Figure S1). Unless otherwise specified, subsequent g-PRISM analyses of the imMKCL scRNA-seq dataset used RECODE-preprocessed data, including the 15,917 genes retained by RECODE.

We also observed that PC1 similarly works beyond cell lines, data modality and time scales. We performed PCA of a published bulk RNA-seq dataset of hPSC-LV-CMs collected from Day 0 to Day 60 of maturation^16^ (see STAR Methods) and confirmed that the transition in the longer-term maturation of this cell line also clearly aligns with PC1 (Figure 1E). Although the samples formed a non-linear trajectory in the two-dimensional PCA space, the expression level of a representative marker gene changed monotonically along the PC1 axis.

### The g-PRISM framework

Based on these preliminary findings, we developed g-PRISM (Gene expression dynamics modeling along the PRIncipal trajectory of Stem cell Maturation). We followed the workflow illustrated in Figure 2A. For the imMKCL scRNA-seq analysis, we applied this workflow to the RECODE-preprocessed data described above. First, g-PRISM determines pseudotime using the PC1 coordinates of all cells (Figure 2B). Then, for each gene, g-PRISM models the transition of the expression values (*y*) along PC1 pseudotime (*x*) by fitting a *d* -degree polynomial curve *f*(*x*) = *c*_0_ + *c*_1_*x* + *c*_2_*x*^2^ + ⋯ + *c*_*d*_*x*^*d*^, where the model complexity *d* is optimized for each gene either by minimizing the Akaike Information Criterion corrected for small samples (AICc) in the bulk RNA-seq case or by minimizing the cross-validation error in the scRNA-seq case (see Method details). This statistically grounded model selection enables modeling of diverse expression kinetics along pseudotime while alleviating the risk of overfitting (Figure 2C).

**Figure 2.**
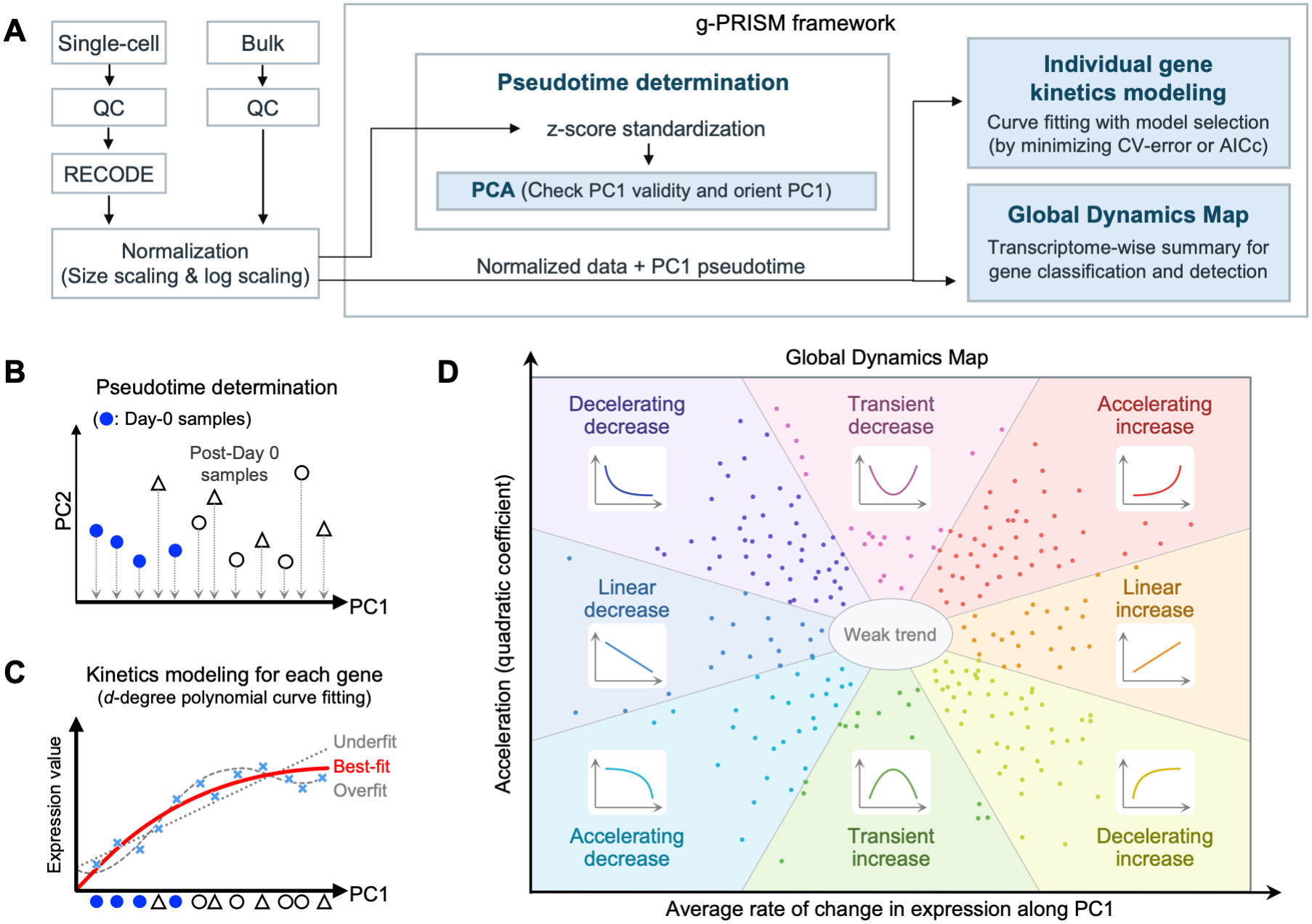
Overview of the g-PRISM framework. (A) A schematic representation of the pipeline we used in this paper. (B) An illustration of typical PCA results, where sampling day alone is insufficient to order cells by maturity levels, but the dominant axis of transcriptional variation is captured by PC1. (C) An illustration of a scatterplot of expression values of a gene along the PC1 pseudotime axis and the best-fit kinetics curve. For each gene, the expression values are fitted as a *d*-degree polynomial function of pseudotime, where the risk of overfitting is controlled by selecting optimal *d* for each gene. (D) An illustration of the “Global Dynamics Map” for all genes analyzed.

In addition to modeling individual gene expression kinetics, g-PRISM summarizes transcriptome-wide dynamics in the “Global Dynamics Map,” a unified and interpretable representation of gene-wise dynamics. To construct the map, g-PRISM fits a quadratic model (*d* = 2) to each gene and represents it as a circle in a two-dimensional space. The horizontal coordinate reflects the average rate of change in expression along PC1 pseudotime, while the vertical coordinate reflects the quadratic coefficient, which measures the curvature of the fitted curve. Thus, genes with an overall increasing trend appear to the right, whereas those with an overall decreasing trend appear to the left. Using percentile-based thresholds (see Method details), g-PRISM groups genes into nine kinetic classes, as illustrated schematically in Figure 2D: accelerated, almost-linear, and decelerated increases or decreases; transient increases or decreases; and weak trend. Genes with more pronounced dynamics generally lie farther from the origin than those with weak trends. To aid interpretation and prioritization, circle size reflects variability in the preprocessed expression values.

### g-PRISM recapitulates expression trends of imMKCL maturation markers

To evaluate the biological validity of g-PRISM, we applied it to single-cell RNA-seq data from imMKCLs undergoing maturation. We first asked whether the inferred trajectory reflected the experimental maturation process. PC1-based pseudotime captured coherent expression dynamics of established megakaryocyte maturation markers (Figure 3A). *TUBB1* and *NFE2*^21–24^ progressively increased, whereas *HMGA1* decreased along the trajectory, consistent with their known expression patterns. Notably, *NFE2* increased before *TUBB1*, suggesting that g-PRISM can resolve the temporal order of gene expression changes (Figure 3A).

**Figure 3.**
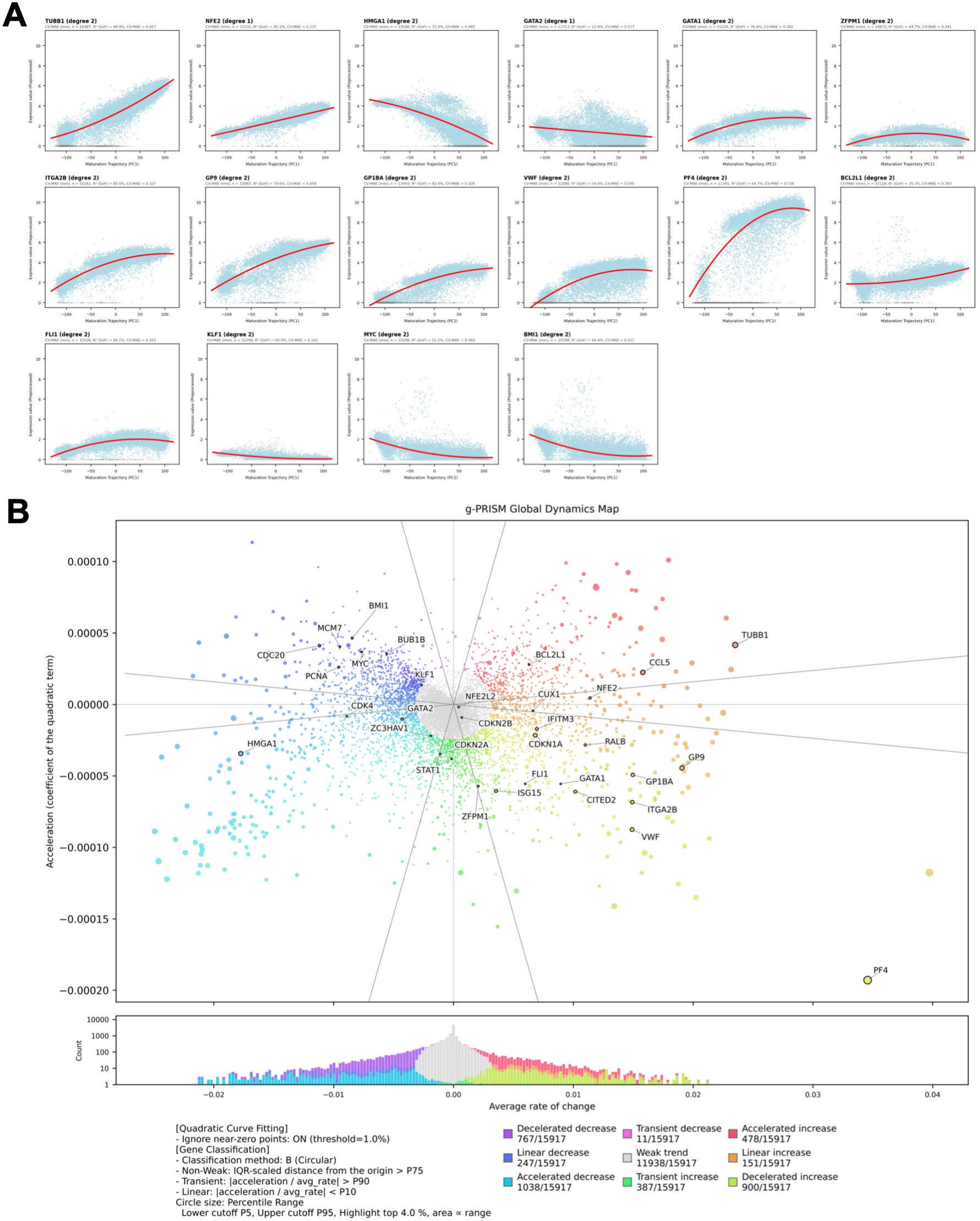
Using scRNA-seq data from maturing hiPSC-imMKCLs at Day 0, Day 2, and Day 3, g-PRISM reconstructs biologically coherent expression kinetics of established marker genes and systematically characterizes and classifies the expression dynamics of 15,917 genes during maturation. (A) Scatter plots of preprocessed expression values of MK and platelet markers along the PC1 maturation trajectory (left: immature; right: mature), together with fitted polynomial curves of degree *d*, with *d* optimized for each gene. (B) Global Dynamics Map of 15,917 genes, providing a transcriptome-wide view of expression dynamics and grouping genes by kinetic pattern. Each point represents a gene. Gene names are shown for selected genes, including those shown in (A).

g-PRISM also captured coordinated changes in megakaryocytic transcriptional regulators. *GATA2*^25^ decreased, whereas *GATA1*^26^ increased and reached a plateau, with *ZFPM1*, encoding the GATA1 cofactor FOG-1,^27^ showing a similar pattern. Known GATA1 target genes, including *ITGA2B, GP9, GP1BA, VWF*, and *PF4*, progressively increased during maturation. In addition, *FLI1*^28^ and *KLF1*^29^ showed opposing expression patterns, consistent with their known antagonistic roles in hematopoietic lineage specification. These results indicate that g-PRISM captures not only gene expression kinetics but also biologically meaningful temporal and regulatory relationships.

Taking advantage of the single-cell resolution of our data, we next examined cell-to-cell variation during maturation. Cell-cycle-associated genes such as *CDC20, BUB1B*, and *PCNA*^30,31^ showed high variability at early stages, which decreased during maturation. In contrast, *MCM7* and *CDK4* also decreased in expression but showed relatively limited cell-to-cell variation. These results suggest that gene expression varies among cells at similar stages of maturation, with the apparent extent of cell-to-cell variation differing across genes and maturation stages.

We then plotted and modeled the individual expression kinetics of all 15,917 genes retained by RECODE to systematically characterize their expression dynamics. All results are available for interactive exploration on the g-PRISM Supplementary Results website (https://g-prism.hayamizu-lab.jp/). Visual inspection of the gene-wise scatter plots suggested that most genes showed little or no change in expression along maturation pseudotime. Among genes with discernible changes, monotonic increases or decreases predominated, whereas more complex patterns were rare. The relatively simple kinetic patterns may reflect the short three-day observation period, as more complex fluctuations or abrupt changes in mRNA abundance are unlikely to occur within such a short time window. We therefore fitted polynomial curves of up to degree two, selecting the optimal degree for each gene by cross-validation to model individual kinetics (STAR Methods).

Together, these results support the biological validity of PC1-based pseudotime for imMKCL maturation in this dataset and show that g-PRISM recapitulates known expression trends of maturation markers and regulatory genes along this trajectory.

### The Global Dynamics Map reveals the landscape of gene expression dynamics during imMKCL maturation

We next used g-PRISM to construct the Global Dynamics Map of the 15,917 genes (Figure 3B), providing a transcriptome-wide summary of expression dynamics along PC1 pseudotime. This map is constructed from quadratic fits for each gene, enabling systematic comparison and classification of expression trends. Each gene is positioned according to its average rate of expression change along pseudotime (horizontal axis) and its quadratic coefficient, which reflects the direction and extent of curvature of the fitted curve (vertical axis) (see STAR Methods for details).

Consistent with the predominance of nearly flat scatterplots described above, 11,938 genes were classified as showing a weak trend. Among the remaining genes, monotonic increases or decreases predominated, whereas transient increases and decreases were rare. Transient decreases were particularly uncommon, possibly reflecting the short three-day observation window discussed above. The MK and platelet markers in Figure 3A stood out on the right in the Global Dynamics Map, as expected from their monotonic increasing trends, and the proliferating MK markers used in this study, such as *HMGA1* and *MCM7*, were placed on the left in this map for their decreasing trends. More precisely, consistent with the individual curves in Figure 3A, *TUBB1* was classified as the accelerated increasing type, *NFE2* as the linear increasing type, *PF4* and *ITGA2B* as the decelerated increasing type, *HMGA1* as the accelerated decreasing type, and *MCM7* as the decelerated decreasing type. *PF4* was one of the most prominent increasing genes, whereas *HMGA1* was prominent among the decreasing genes. The map thus placed these marker-gene trends in the context of all analyzed genes, highlighting their relative prominence within the overall expression landscape.

The Global Dynamics Map also captured the subtle differences in expression kinetics of the three exogenous transgenes in imMKCLs established in Nakamura et al. (2014)^1^. *MYC* and *BMI1* were classified as decelerating decreasing genes, consistent with their suppression after doxycycline withdrawal^1^. In contrast, *BCL2L1* fell within an increasing-trend class rather than the weak-trend class, but lay closer to the origin than *MYC* and *BMI1*, indicating a less pronounced overall trend on the map. This pattern was consistent with the kinetics curve estimated by g-PRISM, in which *BCL2L1* displayed an initial decrease followed by a gradual recovery (Figure 3A). As BCL-XL, encoded by *BCL2L1*, is essential for the viability of mature MKs and platelets^32,33^, this pattern likely reflects a transition from suppression of the exogenous transgene to compensatory upregulation of its endogenous counterpart to prevent apoptosis.

Further inspection of the Global Dynamics Map revealed broader transcriptional changes accompanying the maturation of imMKCLs. For example, the map captured the expected downregulation of cell-cycle-associated genes, including *MKI67, TOP2A, CCNB1*, and *CDK1*, consistent with the established transition toward cell-cycle arrest during megakaryocytic maturation^34^. Beyond this established feature, g-PRISM revealed coordinated declines in genes encoding ribosomal proteins (*RPL* and *RPS* family members) and factors involved in ribosome biogenesis and rRNA processing, including *NPM1, NCL, DDX21*, and *FBL*. Translation-associated genes displayed divergent expression dynamics, with *EEF1A1, EEF1D, EEF1G*, and *EEF2* decreasing, whereas *EIF1B* and *EIF2AK1* increased. Together, these findings identify a coordinated remodeling of ribosome-related biosynthetic and translational regulatory programs along the imMKCL maturation trajectory. We hypothesize that this remodeling accompanies the transition from proliferative expansion to MK maturation, although its effects on ribosome abundance and translational activity remain to be established. Thus, the Global Dynamics Map not only summarizes prominent transcriptional changes during maturation but also highlights coordinated expression patterns that can motivate hypotheses for experimental testing.

### PC1 pseudotime outperforms state-of-the-art methods in recovering known gene expression kinetics during imMKCL maturation

For comparison, we applied three TI methods to the same denoised imMKCL dataset: Slingshot^7^, Monocle 3^6^, and principal curve fitting^15^ (STAR Methods). A principal curve, as defined by Hastie and Stuetzle^15^, is a nonlinear extension of PCA: the fit starts from the first principal component and iteratively bends that line until the curve reaches a local optimum. This construction is used in SCUBA^5^. Slingshot^7^ also fits a principal curve within each lineage, but initializes those curves from a minimum spanning tree on clusters rather than from the first principal component. Because the smoother changes the fitted curve, we tested the two open-curve smoothers implemented in princurve, smoothing splines and lowess, in the 20-dimensional PCA space.

Slingshot did not return a stable axis matching the expected unbranched progression of imMKCL maturation, with *TUBB1* and *NFE2* increasing and *HMGA1* decreasing (Figure 4A). Five runs that differed only in the random seed of the Gaussian mixture model produced either a Y-shaped trajectory with two lineages (three runs) or a single curve (two runs). Figure 4A shows three of these runs: two Y-shaped trajectories and one unbranched trajectory. Normalized expression of *TUBB1, NFE2*, and *HMGA1* along the unbranched curve was inconsistent with the marker dynamics of MK maturation.

**Figure 4.**
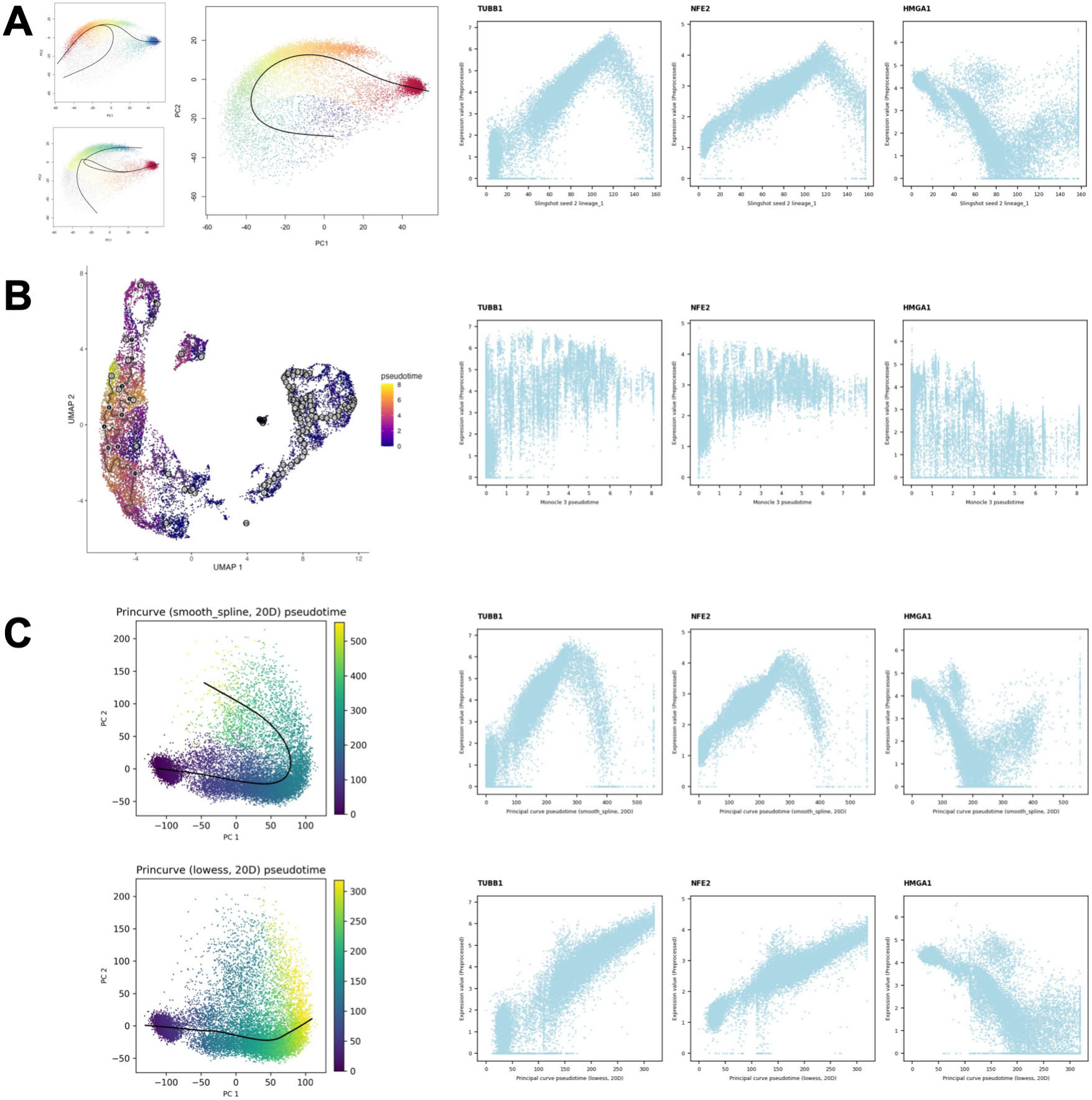
Pseudotime inferred by existing TI methods and corresponding marker-gene expression during imMKCL maturation. (A) Left: Slingshot trajectories from three separate runs: two Y-shaped trajectories (small plots) and one unbranched trajectory (large plot). Right: Normalized expression of *TUBB1, NFE2*, and *HMGA1* against pseudotime derived from the unbranched trajectory; the resulting marker-gene dynamics are inconsistent with established patterns during MK maturation. (B) Left: Monocle 3 pseudotime mapped onto the UMAP embedding, showing a branched, disconnected trajectory. Right: Normalized expression of the same three markers against Monocle 3 pseudotime; substantial noise obscures the expected MK maturation trends. (C) Left: Smooth-spline (top) and lowess (bottom) principal curves fitted in 20-dimensional PCA space and projected onto a PC1-versus-PC2 plot (black curves); point color indicates pseudotime. The smooth-spline curve reverses direction along PC1, whereas the lowess curve remains more closely aligned with the PC1 axis. Right: Expression of the same markers against the corresponding pseudotime. The smooth-spline plots resemble those in Figure 4A; although the lowess curve is more closely aligned with PC1, its expression plots are much noisier than those based on PC1 pseudotime (Figure 3A).

Monocle 3 learned a branched principal graph on its UMAP embedding (Figure 4B). The graph was disconnected across five partitions. Every partition contained Day 0 cells and was rooted separately, so pseudotime restarted near zero inside partitions that consist mainly of later sampling days, instead of increasing along one continuous path. The default graph also permits loops. Normalized expression of the same three markers along this pseudotime was obscured by substantial noise and did not show the expected maturation trends.

Neither principal curve outperformed PC1 (Figure 4C). Both were fit in 20-dimensional PCA space and are drawn by their PC1 and PC2 coordinates. The smoothing-spline curve reversed direction along PC1, and the marker plots along its pseudotime resembled the inconsistent profiles in Figure 4A. The lowess curve remained more closely aligned with the PC1 axis, but expression along its pseudotime was much noisier than expression along PC1 pseudotime shown in Figure 3A. The additional flexibility therefore picked up bends and local scatter rather than a cleaner maturation coordinate.

Together, these comparisons show that procedures designed to discover branching differentiation topologies did not recover a single maturation axis whose marker kinetics agree with known megakaryocyte biology as closely as deterministic PC1 pseudotime. Bending the initial principal-component line did not improve the robustness or the biological interpretability of that axis.

### g-PRISM reveals distinct temporal dynamics of immune- and senescence-related programs in imMKCL maturation

Having established the biological reliability of the inferred pseudotime for tracking imMKCL maturation, we next asked whether g-PRISM could identify the temporal dynamics of immune- and senescence-associated programs during maturation. Primary MKs and imMKCLs exhibit functional heterogeneity beyond platelet production, including immune-related properties^31, 35^–37. In addition, senescence-associated features have been linked to impaired platelet production and aging phenotypes in imMKCLs^34,38,39^. Immune MK subpopulations have been identified in human embryo^40^ and adult bone marrow^35^, and our previous work showed that reduced let-7a-5p activity promotes the expression of RAS family member RALB, giving rise to immune-biased imMKCL subpopulations characterized by upregulated interferon signaling, arrested proliferation, and impaired iPSC-PLT production^31^. Consistent with this connection, Hashimoto et al.^38^ identified STAT1 as an upstream regulator of RALB that links immune signaling to cellular senescence in imMKCLs. Increased STAT1 activity promotes RALB expression and immune-related signaling, accompanied by a senescence-associated phenotype and reduced platelet productivity, whereas STAT1 inhibition enhances platelet production and suppresses senescence^38^. These findings suggest a potential relationship between immune- and senescence-associated programs. However, whether these programs represent a common cellular state or exhibit distinct expression dynamics during maturation remains unclear.

To address this question, we used g-PRISM to examine a predefined set of immune- and senescence-associated genes (see Methods for the complete gene list). In the Global Dynamics Map (Figure 3B), these genes were distributed across different kinetic classes, indicating that their expression did not follow a uniform pattern during maturation. Analysis of individual expression curves further revealed distinct temporal dynamics among these genes (Figure 5A). *STAT1* and *STAT3*, together with the senescence-associated gene *CDKN2A*, exhibited a transient peak in the middle of pseudotime, consistent with previous observations in imMKCLs^38^. In contrast, *RALB* and *IFITM3* increased progressively across pseudotime, whereas *CCL5* showed an accelerated increase toward later maturation. *ISG15* and interferon-induced genes, including *IFI6* and *IFI27*, also generally increased along pseudotime, accompanied by a marked increase in their cell-to-cell heterogeneity. Thus, immune-associated genes did not uniformly follow the temporal expression patterns observed for *CDKN2A* and other senescence-associated genes, indicating distinct transcriptional dynamics between these programs.

**Figure 5.**
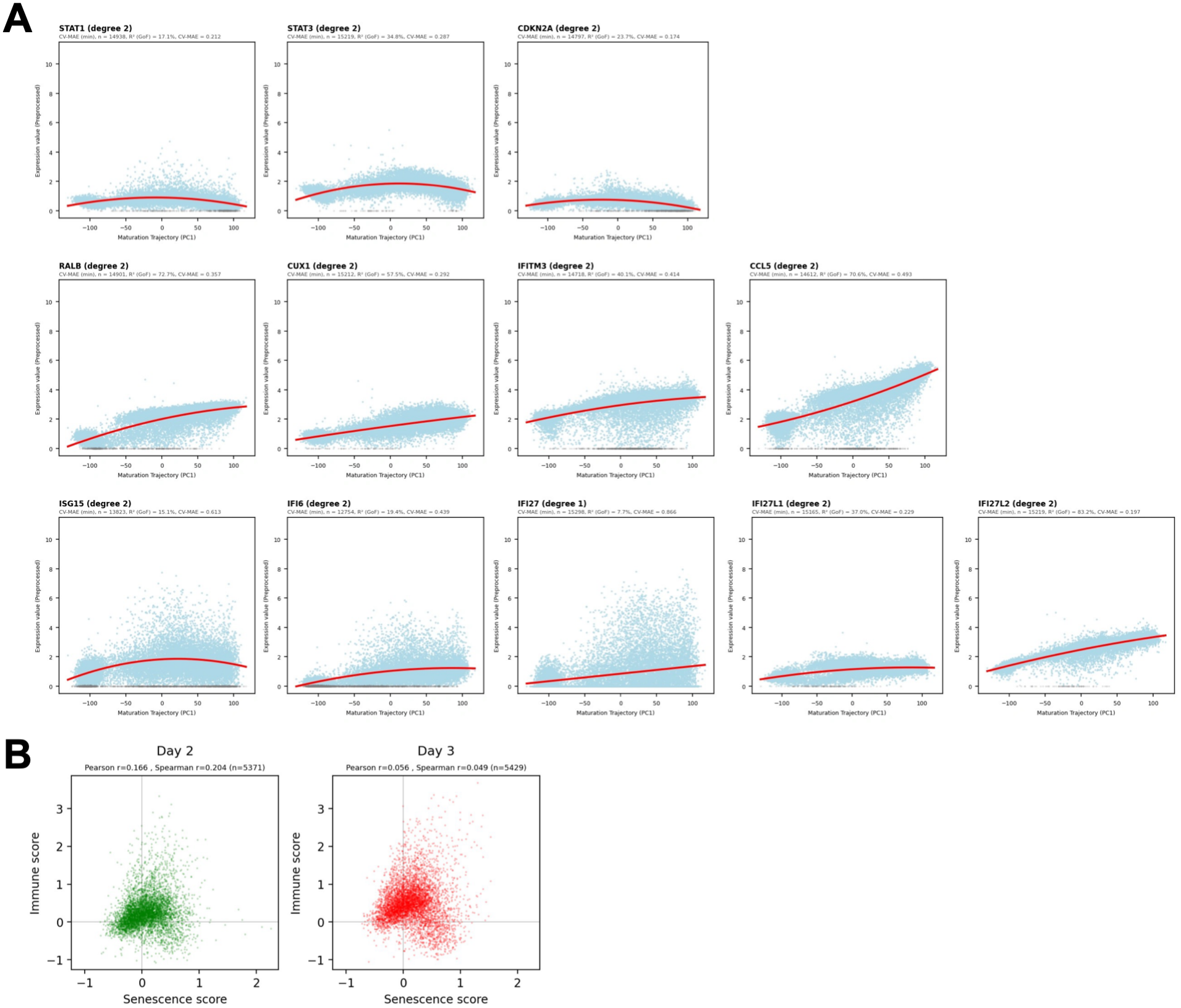
g-PRISM reveals distinct expression dynamics of immune- and senescence-associated genes during imMKCL maturation. (A) Scatter plots of expression values of indicated genes along the PC1 maturation trajectory. (B) Correlation between immune and senescence module scores in Day 2 and Day 3 cells.

We next assessed the relationship between the two programs at the single-cell level by calculating separate module scores for immune- and senescence-associated gene sets (see Methods for the gene list and the calculation method). The two scores showed only weak positive correlations at both Day 2 (Pearson’s r = 0.166) and Day 3 (Pearson’s r = 0.056), indicating limited coordination between the two gene-expression programs across individual cells (Figure 5B). Together, these results suggest that immune-associated and senescence-associated transcriptional programs are not necessarily co-activated during imMKCL maturation and may represent partially distinct cellular features.

### g-PRISM is applicable beyond cell lines, data modality, and time scale

To examine the versatility of g-PRISM beyond scRNA-seq and the imMKCL model, we reanalyzed published bulk RNA-seq data of the maturation of hPSC-LV-CMs^16^. The dataset we analyzed here comprises 50 samples from two distinct hPSC lines profiled at nine time points covering Day 0 to Day 60 of maturation (STAR Methods). While the original study selected 2,000 most significant genes before clustering genes with similar kinetics profiles, we used all the 16,383 genes for the analysis without such pre-selection. This allowed us to depict the kinetic landscape of all analyzed genes and to test whether the Global Dynamics Map can highlight a small number of established key marker genes among them. We then evaluated the estimated expression curves and the Global Dynamics Map for biological validity and consistency with the published findings, using the genes discussed in the original study, including the stage-specific key markers and the top-ranked genes in each of the eight gene clusters with distinct kinetics (Figures 1A and 2B of Dark et al.^16^, respectively; see Method details for the gene list).

We confirmed that g-PRISM reconstructed known marker dynamics along PC1 pseudotime (Figure 6A). *SOX2* decreased monotonically and was lowest at the mature end of pseudotime. *NANOG* and *POU5F1* also decreased sharply. *NANOG* was near baseline from mid-pseudotime. *POU5F1* reached its minimum in the later part of pseudotime. This diminished expression of pluripotency markers is consistent with the 20-day RT-qPCR time course in the original study^16^. In contrast, *HMGA1*, a top-ranked gene in cluster C1 of the original study, decreased throughout pseudotime, slowly at first and then at an accelerating rate, and was still declining at the mature end. *TBXT* showed a sharp early peak and then returned toward baseline, whereas *MSX1* showed a broader peak around mid-pseudotime, followed by a partial decline. *GATA4* increased and reached a plateau by mid-pseudotime. Despite relatively large between-sample variability, the estimated expression curves for both *TNNT2* and *NKX2-5* increased and reached their highest values at the mature end of pseudotime. These patterns follow the stage order of hPSC-LV-CM differentiation and maturation^16^.

**Figure 6.**
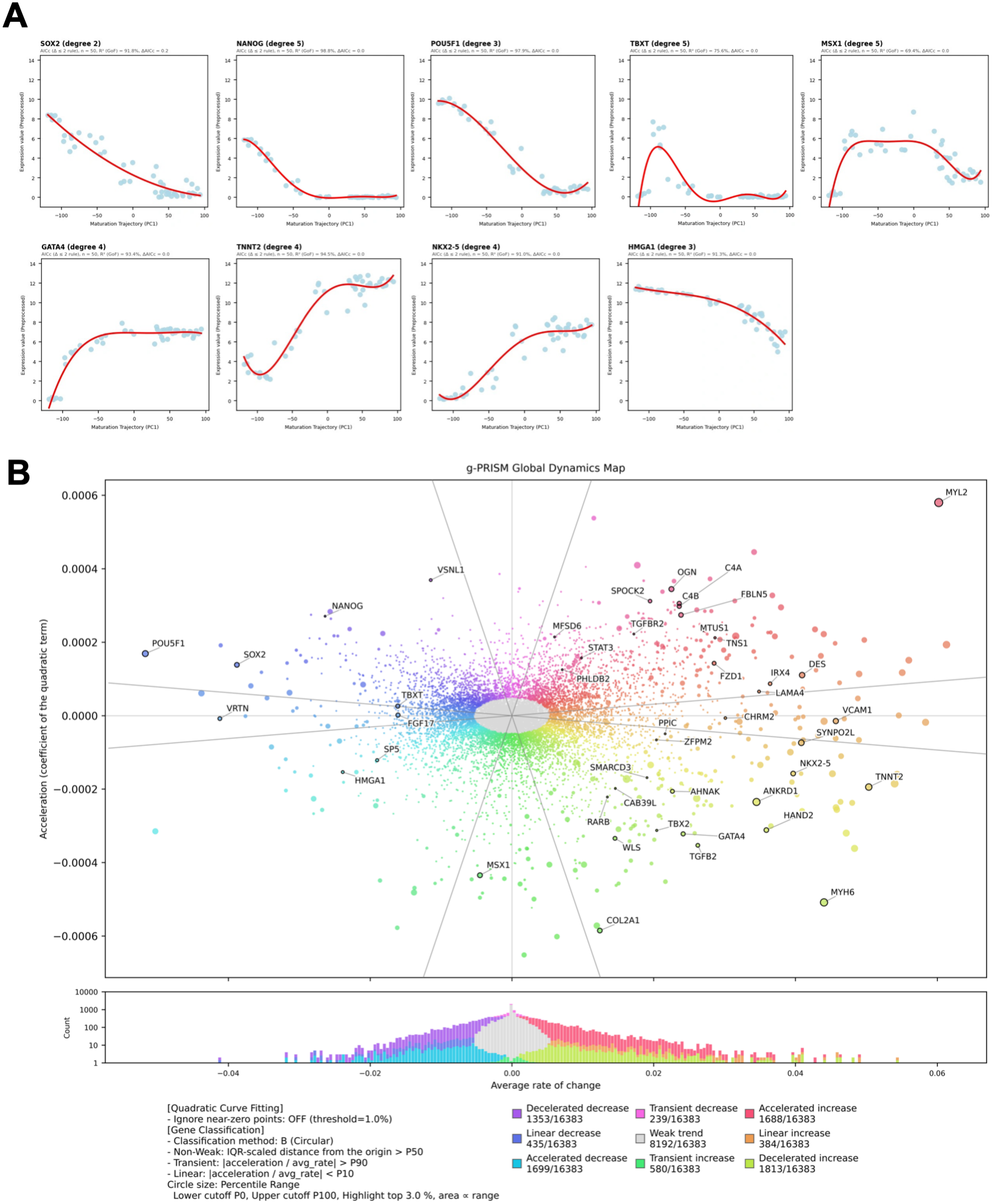
g-PRISM analysis of published bulk RNA-seq data from maturing hPSC-LV-CMs from Day 0 to Day 60. (A) Reconstructed expression kinetics of representative established marker genes examined in the original study. (B) Global Dynamics Map of the 16,383 analyzed genes, summarizing their expression dynamics using quantities derived from quadratic curve fitting and grouping them into distinct kinetic classes. Each point represents a gene. Genes shown in (A) and relevant genes detected in the original study are labeled.

The Global Dynamics Map (Figure 6B) was consistent with these estimated kinetics and provided a more comprehensive and finer-grained view of marker behavior than the original study’s approach, which selected the 2,000 most significant genes, grouped them into eight clusters based on their temporal expression profiles, and highlighted the top six genes in each cluster (48 genes in total)^16^. Of the eight representative markers shown in Figure 1A of the original study, only *POU5F1, TBXT*, and *GATA4* were among those 48 genes, whereas the remaining five markers (*SOX2, NANOG, MSX1, TNNT2*, and *NKX2-5*) were absent from the original study’s top-six lists, despite the marked decreases in *SOX2* and *NANOG* confirmed by RT-qPCR. In contrast, the Global Dynamics Map highlighted all eight markers listed above while also providing a clearer and more comprehensive view of the kinetic trends of these markers and other biologically meaningful genes. For example, all three pluripotency markers (*SOX2, NANOG*, and *POU5F1*) stood out on the map as decelerated-decrease genes, in contrast to the accelerated decrease of *HMGA1*.

The map further resolved differences between markers assigned to the same cluster in the original study. Although the original clustering aimed to group genes with similar expression profiles over time, *POU5F1* and *TBXT* were both assigned to the same cluster despite their distinct kinetics^16^. Their positions on the Global Dynamics Map were consistent with their shared overall decreasing trend but revealed differences that were not apparent from cluster membership alone. *POU5F1* lay far from the origin in the decelerated-decrease class, whereas *TBXT* lay closer to the origin than *POU5F1*, in the upper-left region near the boundary between the linear-decrease and decelerated-decrease classes, but outside the concentration of weak-trend genes around the origin. *TBXT* exhibits subtle kinetics, with a very brief early peak followed by a rapid return to low expression and a prolonged low-expression plateau. Its brief early peak is not well captured by a quadratic fit; over the pseudotime interval, the fitted quadratic curve used to construct the Global Dynamics Map shows a smaller net change than that of *POU5F1* and little curvature, explaining *TBXT*’s comparatively shorter distance from the origin and its position near the class boundary. Its classification as a decelerated-decrease rather than a linear-decrease gene therefore depends on the threshold used to distinguish these classes. The map thus provides a more nuanced representation of *TBXT*’s overall kinetics without overstating the trend captured by the quadratic fit.

Furthermore, comparing the two Global Dynamics Maps revealed distinct overall shapes reflecting differences in transcriptome dynamics across the two time scales. The imMKCL map (Figure 3B), which covers three days of maturation, exhibited a bowtie-shaped pattern with very few large circles toward the upper or lower center of the map. This is likely because genes with marked expression changes, represented by large circles, almost exclusively showed increasing or decreasing trends within this short timeframe. In contrast, the hPSC-LV-CM map (Figure 6B), which covers 60 days of maturation, displayed a cup-shaped pattern in which prominent circles appeared not only along the horizontal axis but also toward the bottom, reflecting the presence of genes with complex non-monotonic kinetics. One example is *MSX1*, a mesoderm induction marker, which exhibited clear inverted V-shaped kinetics along pseudotime and therefore stood out as a large circle toward the lower center of the map. Thus, the Global Dynamics Map captures both the global kinetic landscape and the relative prominence of individual genes, providing a more refined and biologically coherent overview than the previous clustering-based method.

## DISCUSSION

In this study, we developed g-PRISM, a simple and versatile analytical framework for investigating transcriptome dynamics during the maturation of lineage-committed cells. Although many TI methods have been proposed for reconstructing branching or more complex topologies of cell differentiation ^8^, our analysis of scRNA-seq data from maturing hiPSC-imMKCLs demonstrates that a PC1-based simple approach is preferable when the transcriptional variation is dominated by a non-branching maturation process and the primary goal is to reconstruct gene expression kinetics along the linear trajectory. The failure of state-of-the-art TI methods to recover the known kinetics of well-established markers suggests that methods designed for flexible graph topologies are not well suited to such settings. In such cases, imposing unnecessary topological complexity may obscure, rather than clarify, the underlying one-dimensional progression.

Based on the statistical foundation of polynomial curve fitting, g-PRISM characterized the kinetics of all analyzed genes—both protein-coding and non-coding genes—during the maturation of hiPSC-imMKCL over three days and that of hPSC-LV-CM over 60 days. In addition, we demonstrated a bird’s-eye view of the entire transcriptome by the Global Dynamics Map during each maturation process. This map provides a transcriptome-wide visual summary, systematically classifies gene-expression kinetics, and helps prioritize genes with pronounced dynamics. By mapping all analyzed genes into a continuous two-dimensional parameter space, we distinguished genes with different directions and temporal patterns of expression change during each maturation process, as well as the relative prominence of those changes. The Global Dynamics Maps are visually comparable between different cell lines, data modalities, and experimental timescales.

Together, statistical modeling of individual gene kinetics and the Global Dynamics Map provide complementary views of maturation-associated expression changes: detailed gene-wise trajectories and a transcriptome-wide overview of kinetic patterns. From our imMKCL scRNA-seq data, we revealed, for example, what immune- and senescence-related genes are associated with imMKCL maturation and how their expression levels change over the biologically validated PC1 pseudotime. In our re-analysis of the published LV-CM bulk RNA-seq data, g-PRISM not only recapitulated the marker gene kinetics reported in the original study but also provided a more comprehensive and fine-grained view of maturation-associated changes than the method used there. By displaying the kinetic patterns and relative prominence of all analyzed genes without pre-selection, the Global Dynamics Map provided a systematic, transcriptome-wide overview for identifying similarities and differences in gene behavior and prioritizing candidate genes for experimental validation.

In conclusion, g-PRISM provides a practical framework for characterizing gene expression dynamics along linear differentiation trajectories. By grounding pseudotime in PCA and adopting transparent curve-fitting models, it achieves both biological interpretability and quantitative rigor. We expect that g-PRISM will serve as a broadly applicable tool for the systematic dissection of transcriptional programs in stem cell maturation and related progressive biological processes.

### Limitations of the study

The g-PRISM framework is designed explicitly for linear differentiation/maturation trajectories and therefore cannot deal with branching processes. Application to datasets that do not satisfy this assumption would result in incorrect pseudotime and biologically invalid kinetics. It is important to confirm before analysis that PC1 adequately captures the biological progression of interest.

Because the current implementation of g-PRISM selects the best model among degree-*d* polynomial functions, it may struggle with kinetic patterns that fall outside the polynomial model family, such as sustained oscillations, abrupt step-like changes, or sharp transient spikes. Future updates will expand the repertoire of candidate curve families.

We note that the Global Dynamics Map is designed not for a detailed modeling or classification of complex atypical kinetics. For example, genes with V-shaped kinetics and those with W-shaped kinetics could be mapped to similar positions. We recommend using this visual summary in conjunction with the estimated dynamics of individual genes along the pseudotime.

## RESOURCE AVAILABILITY

### Lead contact

Requests for further information and resources should be directed to and will be fulfilled by the lead contact, Momoko Hayamizu.

### Materials availability

This study did not generate new unique reagents.

### Data and code availability

- All datasets used in this study are publicly available from GEO (GSE355912 and GSE203375), as indicated in the key resources table.
- The open-source g-PRISM applications (GUI and CLI) are available at https://github.com/hayamizu-lab/g-PRISM-app.
- All other scripts used for the analyses in this paper are available at https://github.com/hayamizu-lab/g-PRISM-paper.
- The comprehensive kinetics estimation results and the Global Dynamics Maps for the two datasets are interactively browsable at the g-PRISM Supplementary Results website https://g-prism.hayamizu-lab.jp/.
- Any additional information required to reanalyze the data reported in this paper is available from the lead contact upon request.

## ACKNOWLEDGMENTS

This work was supported by JST FOREST Program, Grant Number JPMJFR2135 (to M.H.), and JSPS KAKENHI Grant Number JP21H05047 (Grant-in-Aid for Scientific Research (S), to K.E.).

## AUTHOR CONTRIBUTIONS

M.H. led the conceptual and methodological design of g-PRISM, its software development, computational experiments, biological interpretation of the results, creation of the supplementary results website, and manuscript writing. K.E. directed the imMKCL research. Y.H. performed the scRNA-seq experiments and generated the imMKCL dataset; T.Y. carried out library construction and sequencing. T.M. led preliminary analyses of the imMKCL dataset, developed a prototype method, and performed comparisons with existing methods; Y.K. contributed to development of an initial prototype app and some analyses. S.J.C. and N.T. contributed to biological interpretation and manuscript preparation relevant to imMKCLs.

## DECLARATION OF GENERATIVE AI AND AI-ASSISTED TECHNOLOGIES IN THE WRITING PROCESS

During the preparation of this work, MH used Cursor (Grok Build) to assist in software development, in setting up and running computational experiments (including comparisons with Monocle 3, Slingshot, and Principal Curve), and in constructing the supplementary results website. After using this tool, the author reviewed and edited the code, results, and website content as needed and takes full responsibility for the content of the publication.

## SUPPLEMENTAL INFORMATION

**Document S1. Figures S1–S3**.

## STAR★METHODS

## KEY RESOURCES TABLE

| REAGENT OR RESOURCE | SOURCE | IDENTIFIER |
|---|---|---|
| Chemicals, peptides, and recombinant proteins |  |  |
| SR-1, AhR antagonist | Merck Millipore | Cat#182706 |
| Y-27632, ROCK inhibitor | WAKO | Cat#400084 |
| TA-316 | Nissan Chemical | N/A |
| KP-457 | Kaken Pharmaceutical | N/A |
| Doxycycline | TaKaRa Bio | Cat#Z1311N |
| rhSCF, Stem Cell Factor | R&D System | Cat#255-SC |
| Critical commercial assays |  |  |
| Chromium Next GEM Single Cell 3’ Reagent Kits v3.1 Dual Index | 10x Genomics | Cat#PN-1000269 |
| High Sensitivity DNA Chips | Agilent | Cat#5067-4626 |
| NovaSeq 6000 SP Reagent Kit v1.5 (100 cycles) | Illumina | Cat#20028401 |
| Deposited data |  |  |
| imMKCLs, scRNA-seq data | This paper | GEO: GSE355912 |
| hPSC-LV-CMs, bulk RNA-seq data | Dark et al.<sup>16</sup> | GEO: GSE203375 |
| Experimental models: Cell lines |  |  |
| imMKCL clone 17 | This paper | N/A |
| Software and algorithms |  |  |
| Monocle 3 v1.4.27 (R) | Cao et al.<sup>6</sup> | https://github.com/cole-trapnell-lab/monocle3 |
| Slingshot v2.20.0 (R) | Street et al.<sup>7</sup> | https://bioconductor.org/packages/release/bioc/html/slingshot.html |
| princurve v2.1.6 (R) | Hastie & Stuetzle<sup>15</sup> | https://github.com/rcannood/princurve |
| Scanpy v1.12.1 (Python) | Wolf et al.<sup>41</sup> | https://github.com/scverse/scanpy |
| RECODE, screcode v2.2.0 (Python) | Imoto et al.<sup>17</sup> | https://github.com/yusuke-imoto-lab/RECODE |
| g-PRISM-paper | This paper | https://github.com/hayamizu-lab/g-PRISM-paper |
| g-PRISM-app (Python) | This paper | https://github.com/hayamizu-lab/g-PRISM-app |
| umap-learn v0.5.12 (Python) | McInnes et al.<sup>19</sup> | https://pypi.org/project/umap-learn/ |
| scikit-learn v1.8.0 (Python) | Pedregosa et al.<sup>42</sup> | https://pypi.org/project/scikit-learn/ |
| Python v3.12.14 | Python | https://www.python.org/ |
| R v4.6.1 (Bioconductor 3.23) | R | https://www.r-project.org/ |

## EXPERIMENTAL MODEL AND STUDY PARTICIPANT DETAILS

### Human iPSC-derived immortalized megakaryocyte progenitor cell lines

The human iPSC lines TkDN-Sev2 were established in house. imMKCLs (clone 17) were induced by Dox-inducible defined factors (c-MYC, BMI1, and BCL-XL) from human iPSCs as previously described^1,2^. The use of all cells was approved by the ethics committees at Kyoto University.

## METHOD DETAILS

### hiPSC-imMKCL scRNA-seq data

#### Cell culture and maturation induction

Human iPSC-derived imMKCLs (clone 17) were cultured in a self-renewing state under doxycycline-on (Dox-ON) conditions as previously described^1^. To induce MK maturation, self-renewing imMKCLs were subjected to doxycycline withdrawal (Dox-OFF). This process suppresses the expression of the exogenous transgenes *c-MYC* (*MYC*), *BMI1*, and *BCL-XL* (*BCL2L1*), thereby initiating the transition from proliferation to differentiation.

#### Single-cell RNA-seq library preparation and sequencing

imMKCLs (clone 17) at Day 0, Day 2, and Day 3 post doxycycline withdrawal were obtained and resuspended at 700 to 1200 cells/μL in PBS with BSA. The cells were loaded onto a Chromium Next Gel Beads-in-EMulsion (GEMs) Chip G Single Cell Kit (10 x Genomics, USA). GEM generation and barcoding, reverse transcription, and cDNA generation and library construction were performed following the manufacturer’s protocol (Chromium Next GEM Single Cell 3’ Reagent Kits v3.1 Dual Index, 10 x Genomics). Dual-indexed, single-cell libraries were pooled and sequenced in paired-end reads on a Novaseq6000 system (Illumina).

#### Read alignment and generation of raw count matrix

10 x Genomics-derived Raw sequencing datasets were collected. Reads were pre-processed with the Cell Ranger pipeline v.3.0.2 (10x Genomics). In total, the initial dataset comprised 15,666 cells (4,616 at Day 0; 5,477 at Day 2; 5,573 at Day 3) and 36,601 genes, which were subject to quality control (QC) and preprocessing prior to the main analysis.

#### Quality control and preprocessing of imMKCLs scRNA-seq data

We first performed QC to remove low-quality cells using Scanpy v1.12.1. This was followed by denoising and the exclusion of non-significant genes with RECODE, before normalization and standardization.

#### QC filtering

We excluded low-quality cells with fewer than 200 detected genes and removed genes expressed in fewer than three cells. To eliminate damaged or dying cells, we further filtered out those with anomalously high mitochondrial gene content based on visual inspection of QC distributions. Specifically, we excluded cells with more than 8,500 detected genes and those with mitochondrial gene content of 20% or higher, which resulted in 15,298 cells and 21,802 genes.

#### RECODE

As our approach defines the maturation trajectory based on the principal axis of transcriptional variation (PC1), addressing the high technical noise typical of scRNA-seq data is important to extract true biological signals. Therefore, we applied RECODE to the QC-filtered scRNA-seq data. It mitigates dropout effects via the principal component variance modification and elimination, and helps accurately exclude non-significant genes with low variance^17^. Since the number of samples < 20000, we performed RECODE without downsampling. By RECODE-based statistical significance testing, 15,917 genes out of 21,802 were retained for downstream analyses (Figure S2). RECODE increased the variance explained by PC1 from 4.5% to 28.7% and improved the visual clarity of the maturation trajectory path (Figure 1B–D). This increase was not attributable to gene selection alone: restricting the analysis to the same 15,917 significant genes without denoising increased the variance explained by PC1 only to 6.12%. The overall results of subsequent g-PRISM analyses were not substantially altered by RECODE preprocessing. However, RECODE reduced technical noise, including dropout effects, and in most cases improved the goodness of fit of estimated curves or made expression patterns easier to interpret (Figure S3). We therefore used RECODE-preprocessed data for downstream analyses.

We note that we did not use a batch correction tool, such as Harmony^43^ and iRECODE^44^ in this study. Our scRNA-seq data for imMKCLs at Day 0, Day 2, and Day 3 post doxycycline withdrawal were generated from a single differentiation experiment using one iPSC-derived clone on the same 10x Chromium platform.

Because maturity level and 10x run at each time point are inseparable by experimental design, we did not apply explicit batch correction, which in this setting would risk removing genuine maturation-associated variation along with any run-level technical differences. Consistent with this rationale, PC1 of the QC-filtered raw (non-denoised) expression matrix clearly captured the maturation trajectory. Notably, Day 2 and Day 3 cells largely overlapped in the PCA plot, with little separation between them despite being processed in separate 10x runs (Figure 1B). This indicates that technical noise in this dataset, including dropouts and batch-driven variation across runs, is smaller than the biological signal of interest.

#### Normalization and standardization

Let *p*_*ij*_ denote the RECODE-processed count of gene *j* in cell *i*, and let *P*_*i*_ = ∑_*j*_ *p*_*ij*_ denote the total count for that cell. The size factor *sf* was defined as *sf* = median_*i*_(*P*_*i*_). The size-scaled count *s*_*ij*_ was computed as 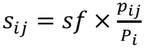, and log_2_-transformation of *s*_*ij*_ yields *x*_*ij*_ = log_2_(*s*_*ij*_ + 1). For PC1-based pseudotime determination, the log-transformed expression values *x*_*ij*_ were further z-score standardized across cells for each gene, such that each gene had mean 0 and variance 1 before PCA. For the other g-PRISM analyses, including curve fitting for kinetics estimation and creation of the Global Dynamics Map, we used the log-transformed values *x*_*ij*_ without this z-score standardization.

### hPSC-LV-CM bulk RNA-seq data

To demonstrate the versatility of the g-PRISM framework, we reanalyzed published bulk RNA-seq data of the maturation of human pluripotent stem cell-derived left ventricle-specific cardiomyocytes (hPSC-LV-CMs) over 60 days^16^. We downloaded the NCBI-generated normalized TPM count matrix for GEO GSE203375. This matrix contains 51 samples from four H9 and two MLC2V differentiation series, 16,383 genes, and nine time points after maturation induction (Day 0, 2, 4, 6, 10, 15, 20, 40, and 60). By visual inspection of a PCA plot, we excluded one outlier sample (H9.h32.d60). The matrix used for analysis therefore contained 50 samples and 16,383 genes. Because this NCBI matrix does not cover the full transcriptome, the sum of TPM values differs from sample to sample. Let *T*_*i*_ = ∑_*j*_ TPM_*ij*_ denote the TPM sum of sample *i* over the genes in the matrix, and let *T*_med_ = median_*i*_(*T*_*i*_) denote the median across the 50 retained samples. We analyzed 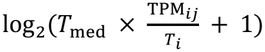.

### Preliminary visualization of the imMKCL dataset

As a preliminary analysis conducted independently of g-PRISM, we visualized the RECODE-denoised and normalized imMKCL dataset using PCA, t-SNE, and UMAP. After gene-wise z-score standardization, 50 principal components were computed with Scanpy v1.12.1 and scikit-learn v1.8.0; PC1 and PC2 were used for the PCA visualization. t-SNE was computed from the 50 principal components with perplexity 30 and learning rate “auto.” UMAP was computed from the same components using 15 nearest neighbors, Euclidean distance, and a minimum distance of 0.5 (umap-learn v0.5.12). The random seed was set to 0. The t-SNE and UMAP results are shown in Figures S1A and S1B, respectively.

### g-PRISM analysis procedures

#### Validity check for PC1 pseudotime

The g-PRISM analysis begins with a two-dimensional PCA, computed with scikit-learn, to see whether the PC1 axis accurately represents maturation progression. For the imMKCL dataset, PC1 explained 28.7% of the total variance, while PC2 explained 9.8%. We confirmed that PC1 accurately captured the maturation progression by using *TUBB1* and *NFE2* as maturity markers and *HMGA1* as immaturity marker (Figure 1D).

For the hPSC-LV-CM dataset, PC1 explained 30.8% variance and PC2 explained 11.4% variance. We confirmed that PC1 captured the progression of hPSC-LV-CM maturation using established immaturity and maturity markers, such as *POU5F1* and *TNNT2*, respectively (Figure 1E).

#### Estimation of gene expression dynamics along the PC1 trajectory

Let *x*_*i*_ denote the PC1 coordinate of sample *i* and *g*_*ij*_ denote the preprocessed expression value of gene *j* in sample *i*. By the one-to-one correspondence between *i* and *x*_*i*_, the quantity *g*_*ij*_ can be regarded as a function *g*_*j*_(*x*_*i*_) of *x*_*i*_, yielding a scatter plot of the points (*x*_*i*_, *g*_*ij*_) for each gene *j*. From this scatter plot, g-PRISM estimates the expression dynamics along the PC1 axis by fitting a polynomial curve of degree *d*:

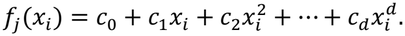

For a fixed degree *d*, the coefficients *c*_*m*_ (*m* = 0, 1, …, *d*) are determined by ordinary least squares (OLS) to minimize the residual sum of squares (RSS). To determine the optimal degree *d*, g-PRISM employs distinct strategies for bulk RNA-seq and scRNA-seq data because of their fundamental difference in statistical properties and sample sizes.

#### Curve fitting and model selection for bulk RNA-seq data

When appropriate log-transformations (e.g., log_2_(TPM + 1)) are applied to bulk data, the assumption that the OLS residuals are normally distributed with a mean of zero generally holds. Theoretically, if the sample size *n* were sufficiently large, this would allow us to determine the optimal *d* by minimizing the Akaike Information Criterion (AIC):

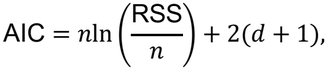

where *d* + 1 is the number of polynomial coefficients (*c*_0_, *c*_1_, …, *c*_*d*_) to be estimated for the degree-*d* polynomial *f*_*j*_. However, bulk time-series datasets often consist of a small number of samples (typically *n* ≤ 50). Because standard AIC asymptotically assumes a large sample size, it tends to underestimate the penalty for model complexity in small datasets, frequently leading to overfitting. To control for this risk, g-PRISM minimizes the AIC corrected for small samples (AICc) (Sugiura, 1978^45^; Hurvich & Tsai, 1989^46^) to select the optimal *d* for each gene. As shown below, AICc introduces a stronger penalty term for small sample sizes, and converges to the standard AIC as *n* increases:

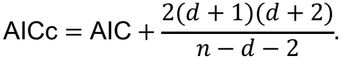

Thus, to estimate the kinetics of gene *j*, for each *d* ∈ {0, 1, 2, …, *d*_max_}, g-PRISM fits a *d*-degree polynomial curve to the data points (*x*_*i*_, *g*_*ij*_) by OLS and computes the AICc value, and finally selects *d* to minimize AICc. Following the practical guideline of Burnham and Anderson^47^, we can further control the risk of overfitting based on the AICc differences: among the polynomial degrees whose AICc values are larger than the minimum by at most 2, select the smallest degree. This rule is particularly useful when *d*_max_ is large.

### Curve fitting and model selection for scRNA-seq data

Unlike bulk RNA-seq data, scRNA-seq measurements suffer from technical noise such as dropouts, and cellular heterogeneity is considerable. Therefore, the residuals of curve fitting often severely deviate from a normal distribution, which invalidates the theoretical justification for using AIC or AICc. Fortunately, scRNA-seq datasets for trajectory inference typically have large sample sizes. Using this advantage, g-PRISM optimizes *d* through cross validation (CV) based on the philosophy that an optimal *d* maximizes the model’s generalization performance.

Unlike with bulk RNA-seq, in scRNA-seq, for many genes *j*, we frequently observed data points (*x*_*i*_, *g*_*ij*_) with nearly zero expression values *g*_*ij*_, regardless of their pseudotime coordinates *x*_*i*_. We suspected that these might represent dropout effects that could not be fully removed by RECODE. Therefore, before performing curve fitting and model selection for each gene *j*, we excluded data points whose expression values fell within the bottom 1% of the observed range of gene *j*. This filtering was omitted for gene *j* if 30% or more of the data points would be removed.

After such filtering, we determined the optimal degree *d* for each gene *j* through a *K*-fold CV procedure. For each *d* ∈ {0, 1, 2, …, *d*_max_}, we estimate the predictive performance of the degree-*d* polynomial model. For illustration, suppose that *n* data points remain after the above filtering. We first randomly partition them into *K* equal-sized folds (when such a partition is not possible, each extra point is assigned to a distinct fold). The prediction error *E*_*d,k*_ of the *d*-degree polynomial on the *k*-th validation fold (1 ≤ *k* ≤ *K*) is calculated as follows: Compute the best *d*-degree polynomial curve *f*_*j*_ via OLS to the data points outside the *k*-th validation fold. Let *I*_*k*_ denote the index set of the *n*_*k*_ data points in the *k*-th validation fold. In this study, we then calculated the prediction error *E*_*d,k*_ of the fitted model *f*_*j*_ on the *k*-th validation fold using the mean absolute error (MAE), 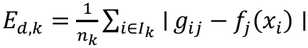. Then, we compute the average prediction error 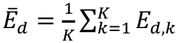, which indicates the generalization performance of the *d*-degree polynomial model. Finally, we select a degree *d* that minimizes *Ē*_*d*_.

For the imMKCL scRNA-seq analysis reported here, we restricted the candidate polynomial degrees by setting *d*_max_ = 2 and selected the degree *d* that minimized the cross-validated MAE. Although we did not use it in this analysis, the g-PRISM app implements the one-standard-error (1-SE) rule^48^ as an optional, more conservative model-selection heuristic, which may be useful when a large *d*_max_ is used.

#### Computation of the kinetics curves for all analyzed genes

By using the method described above, we obtained polynomial curve fitting results for all 15,917 analyzed genes in the imMKCL scRNA-seq dataset and all 16,383 genes in the hPSC-LV-CM bulk RNA-seq dataset. For the scRNA-seq data, we set *d*_max_ = 2 and *K* = 5, and performed *K*-fold CV to determine the optimal degree *d* for each gene by minimizing the MAE. For the bulk RNA-seq data, we set *d*_max_ = 5 and selected the optimal degree *d* for each gene using the AICc difference threshold (≤ 2) described above.

#### Construction of Global Dynamics Map and classification of gene expression kinetics

Independently from the above procedure of rigorous kinetics modeling, g-PRISM also provides a visual summary of the entire dynamics and systematically classifies gene expression kinetics. To this end, g-PRISM uniformly applies a quadratic curve *f*_*j*_(*x*) = *a*_*j*_*x*^2^ + *b*_*j*_*x* + *c*_*j*_ to all genes *j* to approximate their kinetics, and estimates the coefficients by OLS. For scRNA-seq, dropout-like data points may be excluded before this fitting, as described above.

Then, each gene *j* can be mapped to a point 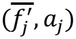 in the two-dimensional parameter space, where *a*_*j*_ is the quadratic coefficient that quantifies the extent of acceleration or deceleration of the fitted curve *f*_*j*_ (*x*), and 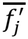 is defined as follows. Let *x*_start_ and *x*_end_ respectively denote the start and end of pseudotime, namely, the minimum and maximum PC1 coordinates *x*_*i*_ across all cells *i*. For any *t* in the interval [*x*_start_, *x*_end_], the slope 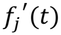 at *t* equals 2*a*_*j*_*t* + *b*_*j*_. We define

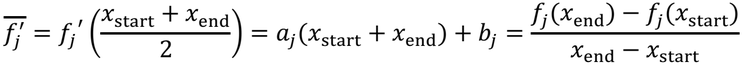

and call this quantity the average rate of change for gene *j*. The value of 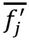 reflects whether *f*_*j*_(*x*) increases or decreases from the start to the end of the pseudotime interval [*x*_start_, *x*_end_]. For example, if gene *j* shows a strong increasing kinetics throughout the pseudotime, then its average rate of change 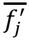 is a large positive number, so the point (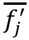, *a*_*j*_) corresponding to gene *j* is placed to the right in this map. More precisely, when its increase is accelerating, *a*_*j*_ > 0 holds and thus gene *j* is placed to the upper right; when its increase is almost linear, *a*_*j*_ is close to 0 and thus gene *j* appears near the positive horizontal axis; when its increase is decelerating, *a*_*j*_ < 0 and thus gene *j* appears to the lower right. The same reasoning applies to the situation when gene *j* shows a decreasing kinetics throughout the pseudotime.

When gene *j* shows non-monotonic kinetics that is neither steadily increasing nor steadily decreasing, their 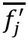 values are neither clearly positive nor clearly negative, so their positions in the map are neither the right nor the left. In this case, we can still consider whether the kinetics of gene *j* is explained by a unimodal curve or not. For example, if the expression of gene *j* initially dramatically decreases and then recovers to the initial level at the end of the pseudotime, then the fitted quadratic curve *f*_*j*_(*x*) approximately captures this V-shaped transition, and its quadratic coefficient *a*_*j*_ is a large positive number. Consequently, gene *j* corresponds to a point in the upper central region in the map. By contrast, if the expression of gene *j* fluctuates during the pseudotime, then both 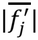 and |*a*_*j*_| are likely to be small. In this case, the position of gene *j* is likely to be near the origin of the map, similarly to uninteresting genes whose expression values did not vary so much throughout the pseudotime.

As explained above, genes with pronounced dynamics lie far from the origin of the Global Dynamics Map. Since the typical magnitudes of 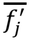 and *a*_*j*_ differ by several orders of magnitude, the Euclidean distance in the original coordinates would be dominated by 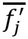. We therefore rescale each coordinate by its interquartile range (IQR) over all genes and define

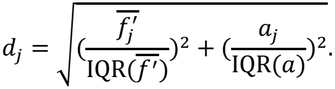

The level sets of *d*_*j*_ are axis-aligned ellipses centred at the origin. Genes whose *d*_*j*_ falls below a prescribed percentile of {*d*_*j*_} are classified as *weak trend*, and the remaining genes are called *non-weak*. The percentile can be chosen according to the dataset and the purpose of the analysis: we used the 75th percentile for the weak trend genes in the hiPSC-imMKCL scRNA-seq dataset, retaining the top 25% of genes, and the 50th percentile for the hPSC-LV-CM bulk RNA-seq dataset, so as to examine a wider range of genes.

The non-weak genes are further classified into eight classes according to the shape of *f*_*j*_ on [*x*_start_, *x*_end_], which is summarised by the ratio

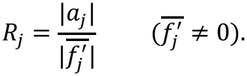

Since 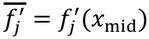 for the midpoint *x*_mid_ of the interval, the vertex of the parabola *y* = *f*_*j*_(*x*) lies at distance 1/(2*R*_*j*_) from *x*_mid_. A large *R*_*j*_ therefore means that the vertex lies near the middle of the interval, so that *f*_*j*_ rises and then falls, or vice versa, exhibiting a transient rather than a monotonic trend; a small *R*_*j*_ means that the vertex lies far outside the interval, so that *f*_*j*_ is almost linear on [*x*_start_, *x*_end_]. In this paper, for both datasets, we regarded *R*_*j*_ as large if it exceeded the 90th percentile *P*_90_, and as small if it fell below the 10th percentile *P*_10_, of the values of *R* over the non-weak genes. In the Global Dynamics Map, these thresholds correspond to the four lines 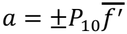 and 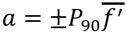 through the origin, which divide the zone of non-weak genes into eight sectors: *transient increase* (*R*_*j*_ > *P*_90_, *a*_*j*_ < 0), *transient decrease* (*R*_*j*_ > *P*_90_, *a*_*j*_ > 0), *almost-linear increase* 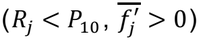, and *almost-linear decrease* 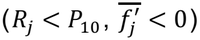 ; the remaining genes, for which *P*_10_ ≤ *R*_*j*_ ≤ *P*_90_, are classified as *accelerated increase* 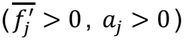, *decelerated increase* 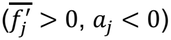, *accelerated decrease* 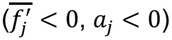, or *decelerated decrease* 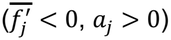.

In our software, each gene *j* is drawn as a circle whose position, color, and size convey complementary information. The position is the point 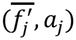 defined above. The colour is determined by the direction in which the gene is seen from the origin of the map, varying continuously through a rainbow palette (red, magenta, purple, blue, light blue, green, yellow-green, and orange), so that genes with similar kinetics receive similar colors and each of the eight classes occupies a contiguous band of color; weak-trend genes are shown in grey instead. The size reflects the variability of the preprocessed expression values of gene *j*, measured by their full range or by a percentile range such as the difference between the 95th and the 5th percentiles. For visual clarity, only the most variable genes are enlarged (e.g., the top 3–5% of genes). Below the map, a stacked histogram of 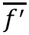 shows how the genes in each bin are distributed among the nine classes, that is, the eight classes above together with weak trend.

### TI methods used for pseudotime comparison

To compare how well pseudotimes inferred by existing TI methods and PC1 pseudotime recapitulate the expected expression patterns of key markers, we applied Slingshot, Monocle 3, and principal curve analyses to the same preprocessed imMKCL dataset, and then plotted the normalized expression of *TUBB1, NFE2*, and *HMGA1* against each method’s pseudotime, using the same normalized values as in Figure 3A. These analyses were run in R v4.6.1 with Bioconductor 3.23. Starting from the RECODE-denoised normalized data matrix, further preprocessing was applied only as each method requires, as detailed below.

#### Slingshot

We used Slingshot v2.20.0 and followed the Slingshot vignette for Bioconductor 3.23. Specifically, we centered the expression values of each gene to mean 0 without scaling them to unit variance, thereby preserving differences in variance among genes, and then calculated the first two principal components (PC1 and PC2). This PCA plane is therefore distinct from the PCA plane shown in Figure 1D, which is computed after z-score standardization. Here, PC1 and PC2 explained 53.6% and 10.3% of the variance. Following the vignette, we performed Gaussian mixture clustering using mclust v6.1.3 on PC1 and PC2. We did not prescribe the number of clusters (Gaussian components); mclust compared 1 (minimum) through 9 (maximum) using the Bayesian information criterion and selected 9 clusters in each of five runs with different random seeds.

After this preliminary procedure, Slingshot was run on the different clusterings and the same two principal components. Lineages and the principal curves fitted to them using the default smoothing spline were determined by the package defaults, without prescribed starting or ending clusters. Two of the five runs produced a single, unbranched lineage. Their pseudotimes were nearly identical, and the result from seed 2 was used for the marker-kinetics plots in Figure 4A.

#### Monocle 3

We applied Monocle 3 v1.4.27 to the RECODE-denoised, normalized data matrix. Because the matrix had already been size-factor normalized and log2-transformed, we set norm_method = “none” and the size factors to 1 to avoid repeating these operations. With the default scaling = TRUE, Monocle 3 centered and scaled each gene to mean 0 and variance 1 and retained the first 50 principal components. It then computed a UMAP embedding using the package defaults: cosine distance, a minimum distance of 0.1, and 15 neighbors. Default Leiden clustering of this UMAP embedding produced 11 clusters in five partitions. A principal graph was learned on the UMAP by reversed graph embedding (under the package defaults, each partition receives its own graph, and the graph may contain loops). For our dataset, Day 0 cells were concentrated at one end of the UMAP, so we used every Day 0 cell as a root. Every cell received a finite pseudotime, defined as the geodesic distance along the graph from these roots and computed separately within each partition.

#### Principal curve analyses

We used princurve v2.1.6. In the RECODE-denoised, normalized data matrix, each gene was standardized across cells to mean 0 and variance 1, and the first 20 principal components were retained. The package-default initial curve coincided with the oriented PC1 axis used in g-PRISM, and the fitted curves retained this orientation. As maturation should not be cyclic, we used the two open-curve smoothers, smoothing splines and lowess. The convergence tolerance was 0.001 and the endpoint stretch was 2, both defaults. The smoothing spline did not meet the convergence tolerance within the default limit of 10 iterations, but converged at iteration 19 after the limit was raised. The lowess fit converged at iteration 5. The curves in Figure 4C are their projections onto the PC1–PC2 plane. For each cell, pseudotime was defined as the arc length along the fitted 20-dimensional curve from its immature end to the cell’s orthogonal projection onto the curve. Fits in both 50- and 100-dimensional PCA spaces took longer than the corresponding 20-dimensional fits but produced nearly identical pseudotimes. For both dimensionalities, the Pearson correlation with the corresponding 20-dimensional pseudotime was approximately 0.999 for the smoothing spline and 0.9997 for lowess.

### Biological evaluation and interpretation

#### hiPSC-imMKCL maturation markers

Prior to the development of our method and the analysis of this scRNA-seq dataset, the following genes were selected as representative markers of MK maturation (*GATA1, GATA2, NFE2, TUBB1, PF4, VWF, ZFPM1, NFE2L2, HMGA1, FLI1, KLF1, ITGA2B, GP1BA, GP9*), hiPSC-imMKCL immaturity (*MYC, BMI1, BCL2L1*)^1^, and MK proliferation (*PCNA, BUB1B, MCM7, CDC20, CDK4*)^35^, based on previous studies and biological knowledge of this cell line. All these genes were among the 15,917 genes retained by RECODE during preprocessing of the scRNA-seq data.

#### Immune-related markers

Chen et al.^31^ used the following immune response-related genes as immune-biased imMKCL markers: *ISG15, IFIT3, IFIT2, IFIT1, CCL5, RSAD2, HERC5, CXCL10, OASL* and *IFI27*. We also used *RALB, CUX1, ZC3HAV1, IFI6, ISG20, STAT1, STAT3, PARP14, B2M, IRF1, SOD2, IFNB1, RALA, IFITM3, LAMP2*, as additional markers. All the genes listed above were among the 15,917 genes retained by RECODE through the preprocessing of the scRNA-seq data.

#### Senescence-related markers

The following senescence and aging-related genes are known to be significantly enriched in low or intermediate quality imMKCL clones compared with high-quality clones^31^: *TGFB1I1, TES, CREG1, NDN, TSPYL5, CDKN2A, MAP1LC3B, CITED2, CRYAB, RHOB, CYP1B1, VIM, FILIP1L, SMPD1, IRF7, TNFAIP3, CDKN1A, ISG15, IGFBP4, S100A11, HSPA2, CDKN2B* and *IGFBP7*. Among these, *NDN, TSPYL5, CRYAB* and *IGFBP7* were filtered by RECODE through the preprocessing of the scRNA-seq data for their low variance, and thus excluded from g-PRISM analysis. We also included four additional markers (*TNF, IL6ST, SERPINE2*, and *GADD45A*) in the senescence-associated module score calculation.

#### Immune- and senescence-associated module scores

To assess the relationship between immune- and senescence-associated programs at the single-cell level, we calculated module scores for immune- and senescence-associated gene sets from the RECODE-denoised imMKCL count matrix (15,298 cells and 15,917 genes). No additional QC filtering was applied for this analysis. As described above (Normalization and standardization), the counts in each cell were scaled to the median library size and log-transformed, without z-score standardization. The senescence-associated gene set comprised seven genes (*CDKN1A, CDKN2A, TNF, IL6ST, SERPINE2, GADD45A*, and *S100A11*), and the immune-associated gene set comprised eight genes (*ISG15, CCL5, IFI27, IFI6, IFIT3, IFITM3, RALB*, and *RSAD2*).

For each gene set, a module score was calculated for every cell with scanpy.tl.score_genes in Scanpy v1.12.1^41^ (ctrl_size = 100, n_bins = 25, random_state = 1, use_raw = False). This score is the average expression of the genes in the set minus the average expression of reference control genes randomly sampled from genes with similar average expression^49^; control genes were sampled independently for the two scores. The scores were calculated once using all cells. The Pearson correlation coefficient between the immune-associated and senescence-associated module scores was then calculated within Day 2 (n = 5,371) and within Day 3 (n = 5,429) cells separately (Figure 5B).

#### hPSC-LV-CM maturation

We used the following genes discussed in the paper of Dark et al.^16^. We considered eight key representative markers listed in Figure 1A of their original study^16^. These markers correspond to specific developmental stages: *NANOG, POU5F1*, and *SOX2* for hPSCs (before Day 0); *TBXT* and *MSX1* for mesoderm induction (Day 0–Day 2); *GATA4* for cardiac induction (Day 2–Day 4); and *TNNT2* and *NKX2-5* for differentiating cardiomyocytes (Day 6–Day 10). We confirmed the biological validity of PC1 pseudotime (Figure 1E) using these markers.

We also examined the genes available in the NCBI-generated normalized TPM count matrix among the top six genes from each of the eight clusters C1–C8 presented in Figure 2B in Dark et al.^16^: *HMGA1, VRTN, FGF17*, and *SP5* for C1 (not in matrix: *DNMT3B* and *LINC01356*); *POU5F1* and *TBXT* for C2 (not in matrix: *AL591742*.*2, ESRG, AC009446*.*1*, and *D21S2088E*); *TGFBR2, STAT3, MYL2, MTUS1*, and *TNS1* for C3 (not in matrix: *PLP2*); *IRX4, LAMA4, VCAM1, MYH6, GATA4*, and *SMARCD3* for C4; *WLS, TBX2, TGFB2, CAB39L, COL2A1*, and *RARB* for C5; *ZFPM2, DES, PPIC, FZD1*, and *C4A* for C6 (not in matrix: *CD99L2*); *C4B, CHRM2, HAND2, ANKRD1, SYNPO2L*, and *AHNAK* for C7; and finally, *VSNL1, SPOCK2, MFSD6, OGN, FBLN5*, and *PHLDB2* for C8. Note that the genes examined from these clusters included three of the eight key markers listed above: *POU5F1, TBXT*, and *GATA4*.

