## Supplemental Figures for "Characterizing transcriptome dynamics during human iPSC-derived megakaryocyte maturation with g-PRISM: a simple and versatile framework"

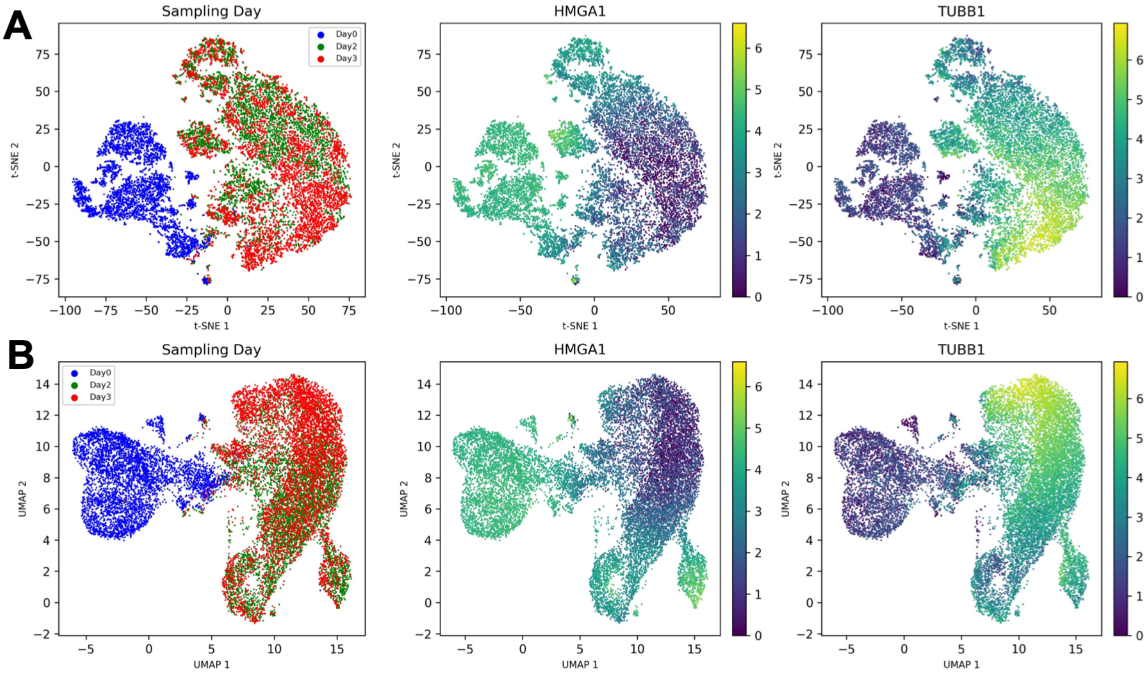


**Figure S1. t-SNE and UMAP visualization for the RECODE-preprocessed scRNA-seq data of maturing imMKCLs.**
(A) t-SNE embedding colored by sampling day (left), *HMGA1* expression (middle), and *TUBB1* expression (right).
(B) UMAP embedding colored by sampling day (left), *HMGA1* expression (middle), and *TUBB1* expression (right).

_

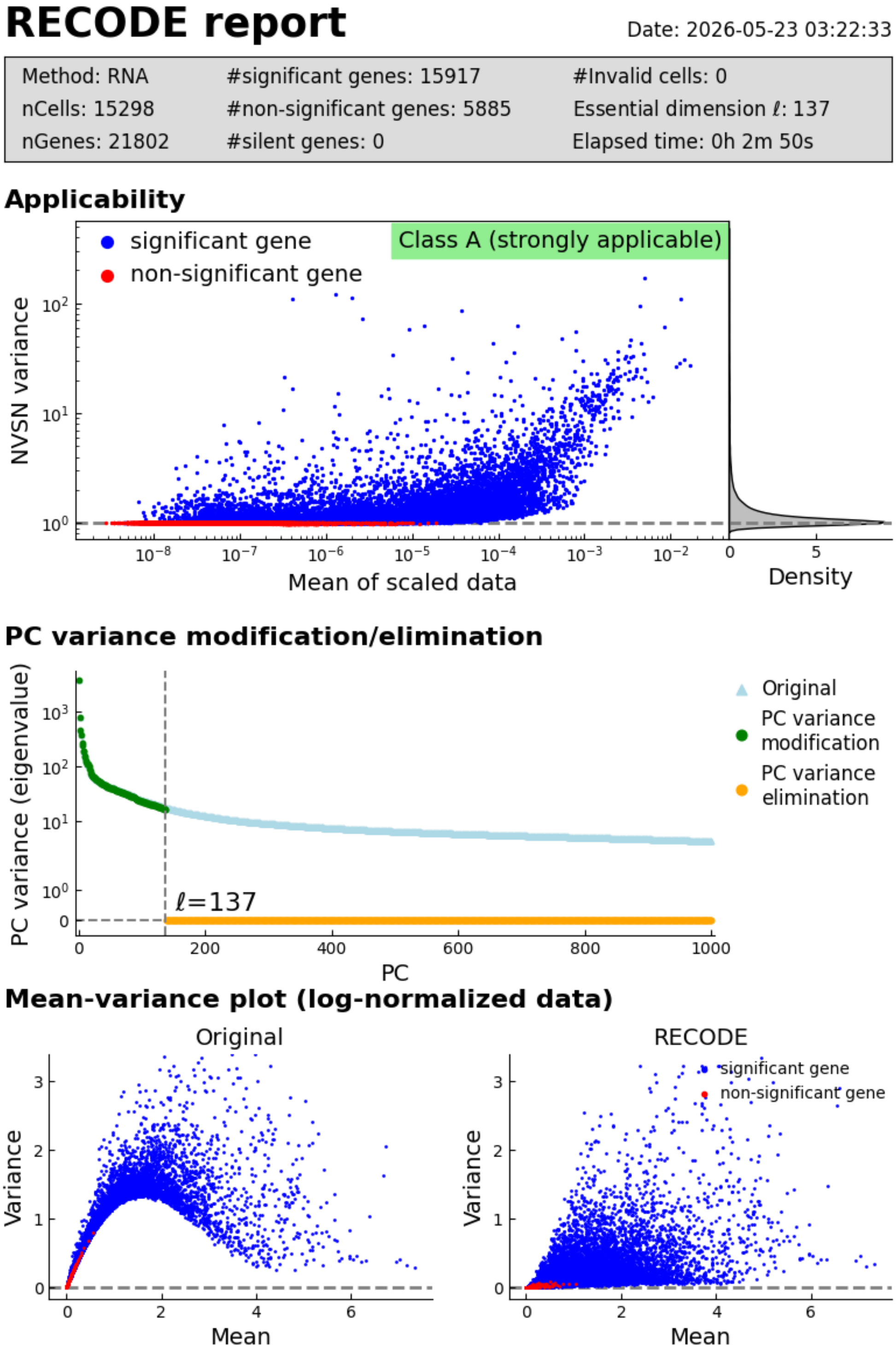


**Figure S2. RECODE report for imMKCL scRNA-seq data.**
RECODE classified 15,917 of 21,802 genes as significant. The applicability plot labels the dataset as Class A (“strongly applicable”), and the eigenvalue plot shows the principal components subject to variance modification or elimination. In the mean–variance plots, non-significant genes (red) cluster at low variance after RECODE, while significant genes (blue) show a wider range of variances.

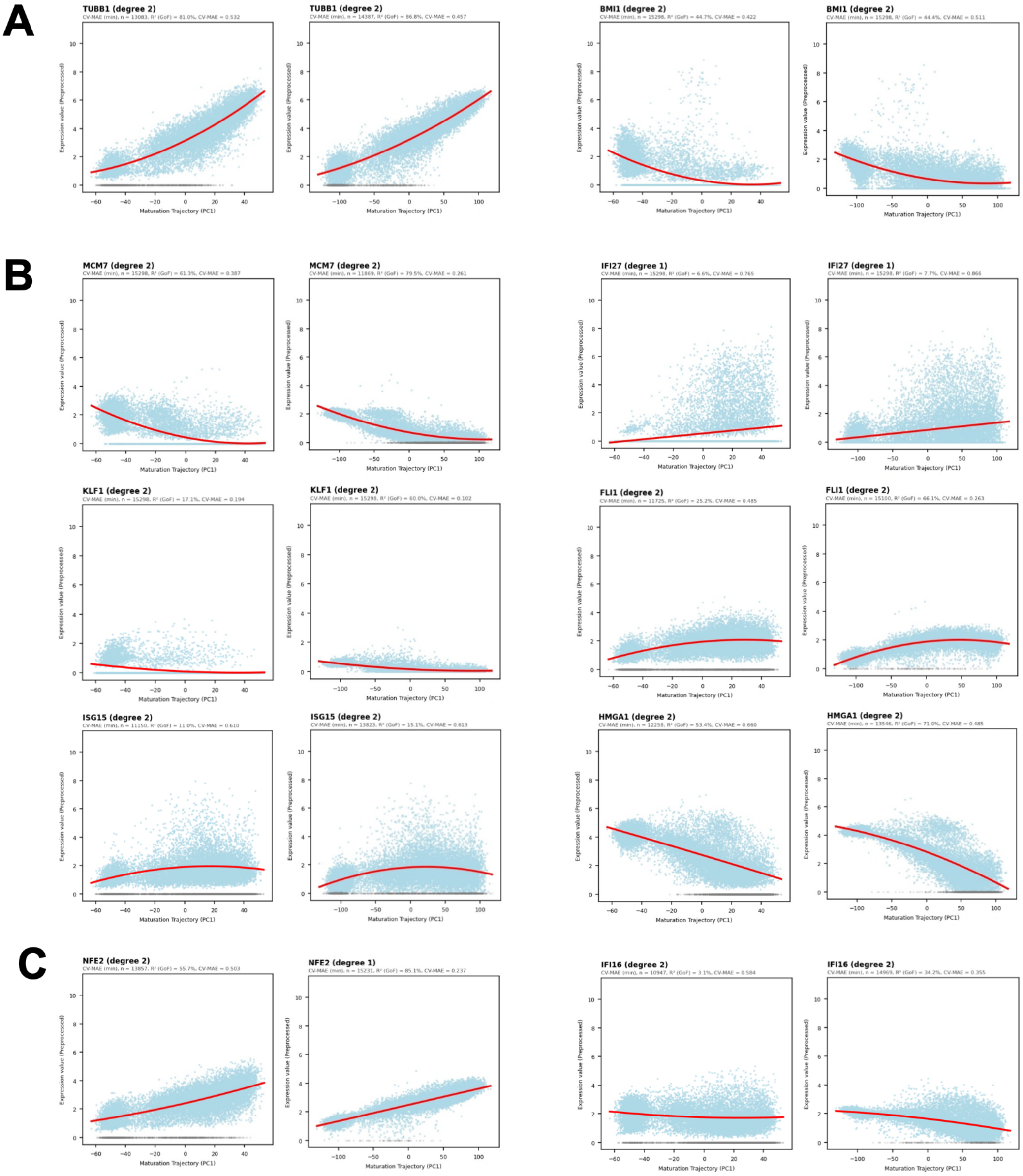


**Figure S3. Comparison of g-PRISM analyses of imMKCL scRNA-seq data with QC alone (left) and with QC followed by RECODE preprocessing (right).**

(A) For most genes, the RECODE preprocessing (denoising and gene selection) has little effect on the shapes of the estimated curve, whereas the goodness of fit $R^2$ generally improves after denoising and dropout handling.

(B) For some genes, denoising makes the scatterplots easier to interpret, although the estimated curve shapes remain largely unchanged.

(C) Examples in which RECODE changes the estimated curve shapes.
